# An AI-driven epistemic knowledge graph maintains an adjudicated claim state, not just retrieved evidence, as clinical trial and regulatory records evolve

**DOI:** 10.64898/2026.12.02.770764

**Authors:** Nima Nouri, Pablo Cabaleiro, Brian Goldstein, Ivan Jinkus, Gaston Quiroga, Andrew Holder, Lefteris Maniatis, Ronen Artzi, Pablo Cingolani

## Abstract

Records of scientific knowledge change as new evidence arrives, and each change can narrow, replace or leave intact earlier claims. Retrieval makes evidence accessible, but maintaining knowledge also requires preserving which claims a change replaces and which it leaves standing. We present Sage, an AI-driven system that builds and maintains an epistemic knowledge graph. Using language models, Sage interprets each new record against the claims already held, records the sources that support each claim, and adjudicates contradiction and supersession according to each claim’s scope, valid time and source authority. These relationships persist across updates with their provenance, and each claim’s standing is recorded with the claim. We compared Sage with five established baselines, from standard retrieval-augmented generation to graph-based systems, using a constructed record and real oncology clinical-trial and regulatory documents spanning multiple time points. Sage’s comparative advantages extended from preserving revision scope and carrying forward unchanged values to ordering events across records and supplying evidence specific to the subject of each question. It also declined more reliably when the records held no answer, and its build used substantially fewer tokens than every graph baseline. The findings support maintaining the interpretation of evidence as knowledge that can be reused, inspected and revised as its sources change. Such knowledge could provide a traceable basis for AI-assisted decision-making systems.

## Introduction

Any field that records its knowledge must also reckon with how that knowledge changes. Findings are refined, overturned and sometimes reinstated as new evidence arrives. A conclusion once well supported may be narrowed by later evidence, superseded by a stronger study or called into question. The reliability of recorded knowledge therefore depends on more than preserving statements: it also depends on preserving how new evidence supports, challenges or replaces the claims already held. Clinical trial records illustrate this problem. A registry can retain a revision history while presenting the latest version of each record as current. A protocol amendment may change an endpoint or a dose without invalidating results obtained under earlier conditions. An analyst following hundreds of trials must identify the revised values and determine which earlier findings remain applicable and under what conditions.

Large language models have made it practical to extract claims from text, retrieve relevant evidence, synthesize across sources, and generate answers^1, 2, 3^. In retrieval-augmented generation, evidence is assembled and interpreted anew for each query^2, 3^. Keeping a body of knowledge current requires a durable account of how claims relate and how new evidence changes their standing. That account must persist between tasks. This becomes more demanding in fields with large, frequently updated bodies of evidence, where each question typically draws on only part of the available record.

Maintaining such an account requires more than storing or locating information. Claims must be compared across documents with attention to their scope, including the subjects and conditions to which they apply. Each claim must remain linked to its supporting evidence^4^. Support, contradiction and supersession must be recorded as distinct relationships. Interpreting those relationships requires source authority^5^, the weight a source carries according to its type. It also requires valid time^6^, the date from which a source’s statement holds, as distinct from the date it was recorded. As new evidence arrives, these relationships must be updated without erasing the sources or rules behind earlier decisions about how claims relate. This keeps competing claims distinct and allows later queries to use prior adjudication rather than reconstruct it.

The problem of keeping recorded knowledge consistent as it changes has a long history. Truth maintenance systems record the justifications and dependencies behind beliefs, allowing conclusions to be reconsidered when their supporting assumptions change^7, 8^. Belief revision formalizes how a body of beliefs should change minimally when new information arrives^9^. Collaborative knowledge bases attach qualifiers, references and ranks to individual statements, allowing a statement to be marked deprecated without being deleted^10^. Truth-discovery methods assess conflicting claims using estimates of source reliability^11, 12^. Prior work has also used graphs to represent degrees of belief and conflicting beliefs^13, 14^. Language models broaden the practical means of deriving and aligning claims from text. The question is how to connect that interpretation to persistent knowledge maintenance as documents change.

Existing systems address parts of these requirements, but differ in what they store and how they handle change. Graph-based systems such as GraphRAG^15^, LightRAG^16^ and HippoRAG^17^ organize retrieval around stored entities and relations. Provenance-aware approaches retain links from graph elements to their source evidence^15, 18^. Temporal systems such as Graphiti^18^ represent changing facts through timestamps or validity intervals and support incremental updates or invalidation of outdated relations. Conflict-aware methods arbitrate disagreements within retrieved evidence or between retrieved facts and a model’s prior knowledge before generating an answer^19, 20^. Agent-memory systems store and update what an agent learns across sessions^21, 22^, and concurrent work applies database transaction principles to persistent memory for language-model agents^23, 24^. These systems define how beliefs are added to memory, how contradictions are resolved and how errors are corrected.

Together, these approaches provide components of an epistemic state, but each lacks at least one element needed to maintain one across an evolving document corpus. Graph-based representations can retain distinct sources and relations, but without explicit adjudication they do not determine or persist how disagreement changes the standing of a claim. A policy based on temporal order alone can allow weaker recent evidence to displace stronger earlier evidence. A policy based only on source authority can retain a claim after the conditions under which it applied have changed. The conflict-aware approaches resolve disagreement when answering a query, rather than preserving the resulting claim relations across updates. Transactional memory systems preserve belief updates and their provenance, but focus on records in agent memory. The requirement addressed here is to maintain an epistemic state across an evolving document corpus, aligning comparable claims and preserving their evidence relationships and revision lineage under a single update policy that considers scope, valid time, and source authority together.

The distinction is whether the answer is conditioned on the active corpus or on a claim state carried across updates. A system that assembles evidence for each query can be represented as

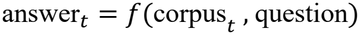

where corpus_*t*_ is the active corpus at time *t* and *f* includes any indexing and retrieval performed over it. That index may be built incrementally rather than rebuilt at each update, but indexing alone does not establish an adjudicated claim state, so the answer remains conditioned on the corpus as it stands when the question is asked. A system that maintains claim state instead computes

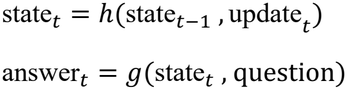

where update_*t*_ denotes documents added, revised, replaced, or withdrawn at time *t*, and state_*t*_ is the claim state after that update. The update policy *h* adjudicates new claims against those already held, considering scope, valid time and source authority, and records the result with its provenance. These records persist between updates. The answering function *g* retrieves claims from state_*t*_, with their recorded standing, and generates an answer from them.

We develop Sage as a system of the latter form (**Fig. 1**). Sage builds and maintains an epistemic knowledge graph^25, 26^: a graph that preserves claims, their evidence and provenance, and the adjudicated relations from which their standing is derived as records evolve. Sage’s knowledge is organized in three levels. A note records evidence from one source, identifying the document and where the evidence appears. A claim brings together comparable notes into one proposition while retaining their evidence links. A page presents a cited synthesis of the claims about an entity. Notes, with their source documents, form a primary tier that is kept permanently; claims and pages form a derived tier, recomputed when their sources change (**Fig. 1e**). Sage aligns claims whose scopes are compatible and records support, contradiction and supersession between them with provenance (**Fig. 2**). From these relations, it derives whether a claim is current or superseded and whether it is contested. Valid time and source authority govern that adjudication as new evidence enters the corpus. Together, the levels form a Note-to-Claim-to-Page chain, so every page can be traced through its claims to the notes and documents behind them.

**Figure 1.**
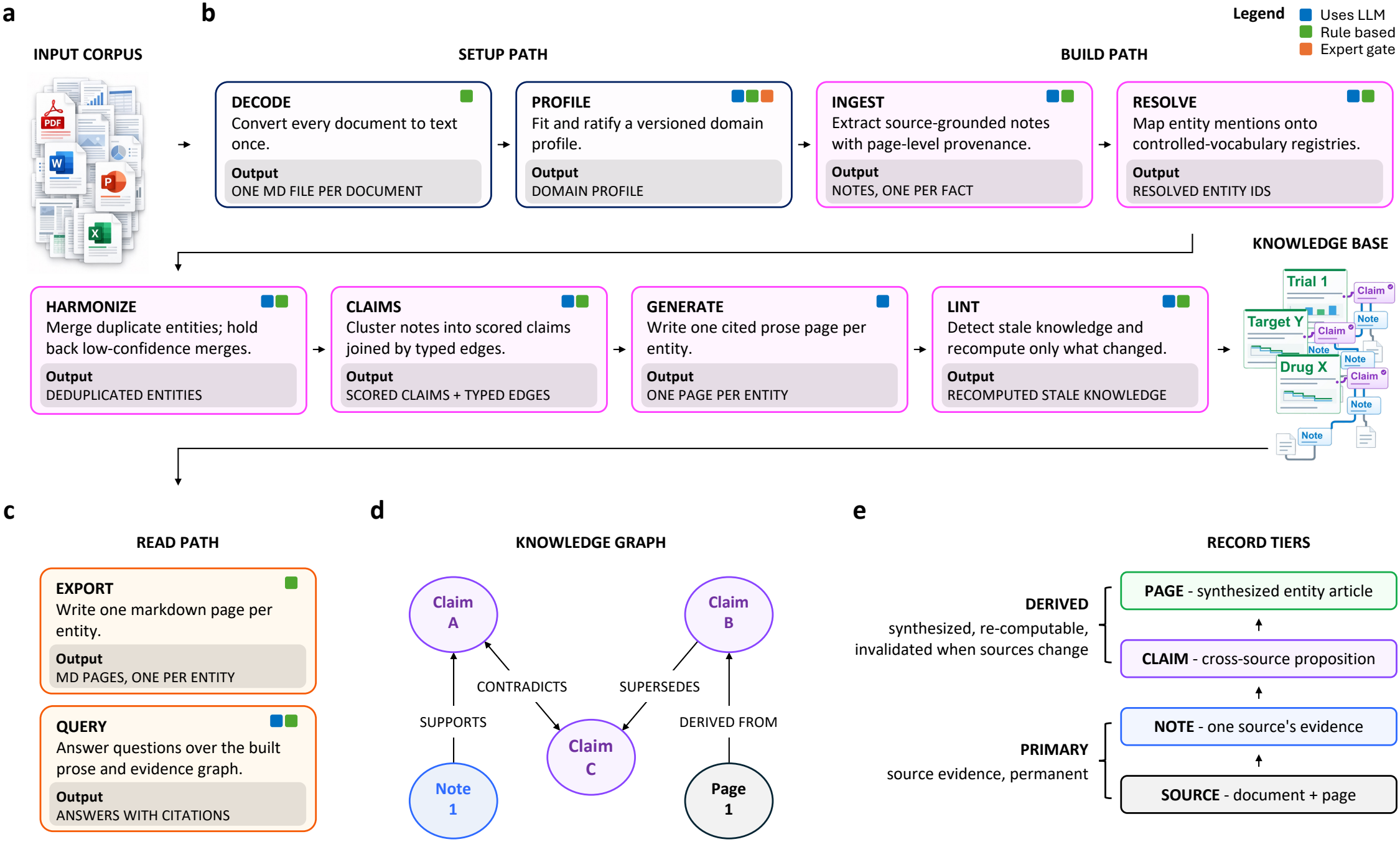
Sage builds a persistent epistemic state from source documents. **a**, The input is a heterogeneous document collection. **b**, Documents are built into the record by one ordered pipeline of eight stages, each box giving the stage, what it does, and the artifact it commits; each colored square marks one way the stage is carried out (legend, top right). The setup path, *decode* and *profile*, prepares the corpus once; the build path, from *ingest* to *lint*, builds the record from it. *Decode* converts every document to text once, and every later stage reads that text. *Profile* fits a versioned description of the corpus that a domain expert ratifies before any document is read with it. *Ingest* extracts one note per fact stated, with page-level provenance. *Resolve* maps entity mentions onto controlled-vocabulary registries, and *harmonize* merges the duplicates that remain and holds back low-confidence merges. *Claims* clusters notes into scored claims joined by typed edges, and *generate* writes one cited prose page per entity. *Lint* detects knowledge that new documents have made stale and recomputes only what changed. A later run adds to the record rather than rebuilding it. **c**, Two read paths over the built record. *Export* writes one markdown file per entity page, for expert review and release; *query* answers a question from the stored prose and evidence graph, with citations. **d**, Claims are joined by a closed vocabulary of four typed edges. *Supports* links a note to a claim it evidences, and *derived from* records what a claim or page was built out of. *Supersedes* is committed only when a newer claim of at least equal authority can be ordered confidently ahead of an older one that contradicts it; where that order cannot be established the pair stays *contradicts*, and therefore contested. **e**, The record has two tiers. Sources and notes are primary and permanent; claims and pages are derived, are re-computable from the tiers below them, and are invalidated when their sources change. Every claim and page resolves back to the document and page it came from.

**Figure 2.**
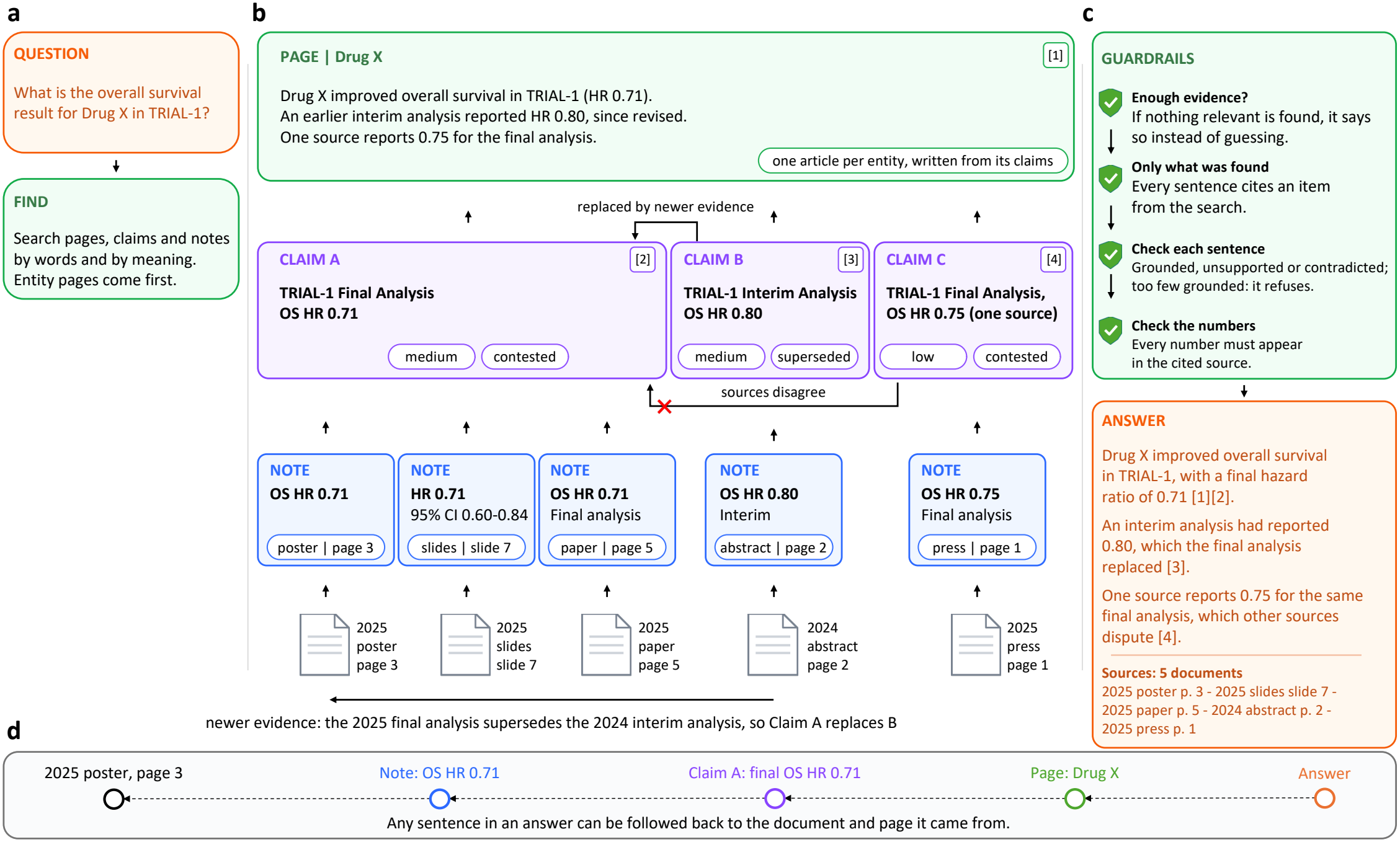
Sage answers from recorded claims with a traceable path to source evidence. Schematic, with illustrative identifiers and values. **a**, The question and the search: pages, claims and notes are searched by words and by meaning, entity pages first. **b**, The state the search reaches, read from the bottom. Five documents report the overall-survival result of TRIAL-1 for Drug X: a 2025 poster, slide deck and paper give the final-analysis hazard ratio of 0.71, a 2024 abstract gives the interim value of 0.80, and a 2025 press release gives 0.75 for the same final analysis (bottom row). Ingest records one note per source statement, each tied to its document and page (third row). Notes that state the same proposition are grouped into one claim (second row). Claim A (final analysis, 0.71, three notes) supersedes Claim B (interim analysis, 0.80), because the final analysis is newer evidence of at least equal authority. Claim C (0.75, one source) disagrees with Claim A, and neither can be ordered ahead of the other, so the pair stays contradicted: both are marked contested, and Claim C, resting on one source, has low confidence. The entity page for Drug X is written from these claims and states the current value together with the value it replaced (top row). **c**, Four checks run before the answer is shown: that relevant evidence was found, that every sentence cites a retrieved item, that each sentence is grounded in what it cites, and that every number appears in its cited source. The answer gives the final value, says which value it replaced and that one source disputes it, and lists the five source documents. **d**, Any sentence of the answer can be followed back from the page through its claim and note to the document and page it came from.

We evaluate Sage against five retrieval baselines spanning graph, temporal and vector architectures: GraphRAG^15^, LightRAG^16^, HippoRAG-2^17^, Graphiti^18^ and a standard retrieval-augmented generation pipeline, Vanilla RAG^2^. The evaluation uses a constructed record and publicly available oncology clinical-trial and regulatory documents. The evaluations examine whether a maintained epistemic state provides a coherent, traceable basis for interpreting evolving evidence and reasoning across records and time. Specifically, we assess whether systems preserve revision scope, report current values, decline when the records hold no answer, order events across records and retrieve and cite evidence for the trial being queried. We also compare token consumption during the build.

If interpretation can be maintained alongside its sources, the record of a field becomes more than a collection of evidence: it becomes an evolving account of what that evidence justifies and what remains unresolved.

## Results

### Sage records the scope of a revision and preserves unaffected claims

Institutional records do not stand still. A trial registry presents the latest version of a record as current; earlier versions survive only in its history, which a reader of the current record does not see. A regulatory review can confirm the current value on its own grounds without mentioning the earlier value. A conference abstract published years later can report work conducted under the earlier regimen. A system reading such a record must do more than find the text. It must determine which of two values the record treats as current, and on what basis. Harder still, it must determine what the revision does not affect. That question often goes unanswered, because a revision to one part of a record says nothing explicit about the parts it leaves standing. We therefore asked: can a system determine the scope of a change from the documents alone, or must it also record how the documents relate?

We specified a scenario in which a trial revises its primary endpoint and registered intervention dose, and composed four documents to represent it (**Fig. 3**). We released them in three waves, each representing the corpus at one point in the record’s history. Every wave went to Sage and to five retrieval baselines: GraphRAG, LightRAG, Graphiti, HippoRAG-2 and Vanilla RAG. Vanilla RAG, our non-graph reference, retrieves text chunks by similarity to the question. We evaluated Vanilla RAG with 40, 20 and 5 retrieved chunks. We evaluated GraphRAG with its standard indexing prompts and with prompts tailored to the corpus. Each configuration (nine in total) received the same corpus at each wave. Sage and the four graph baselines updated their indexes from the previous wave, as each supports. No system was asked to delete the removed record, so these systems kept what they had indexed from it. Vanilla RAG, which has no incremental update, rebuilt its index from each wave’s corpus, so the removed record was absent from its index at waves 2 and 3.

**Figure 3.**
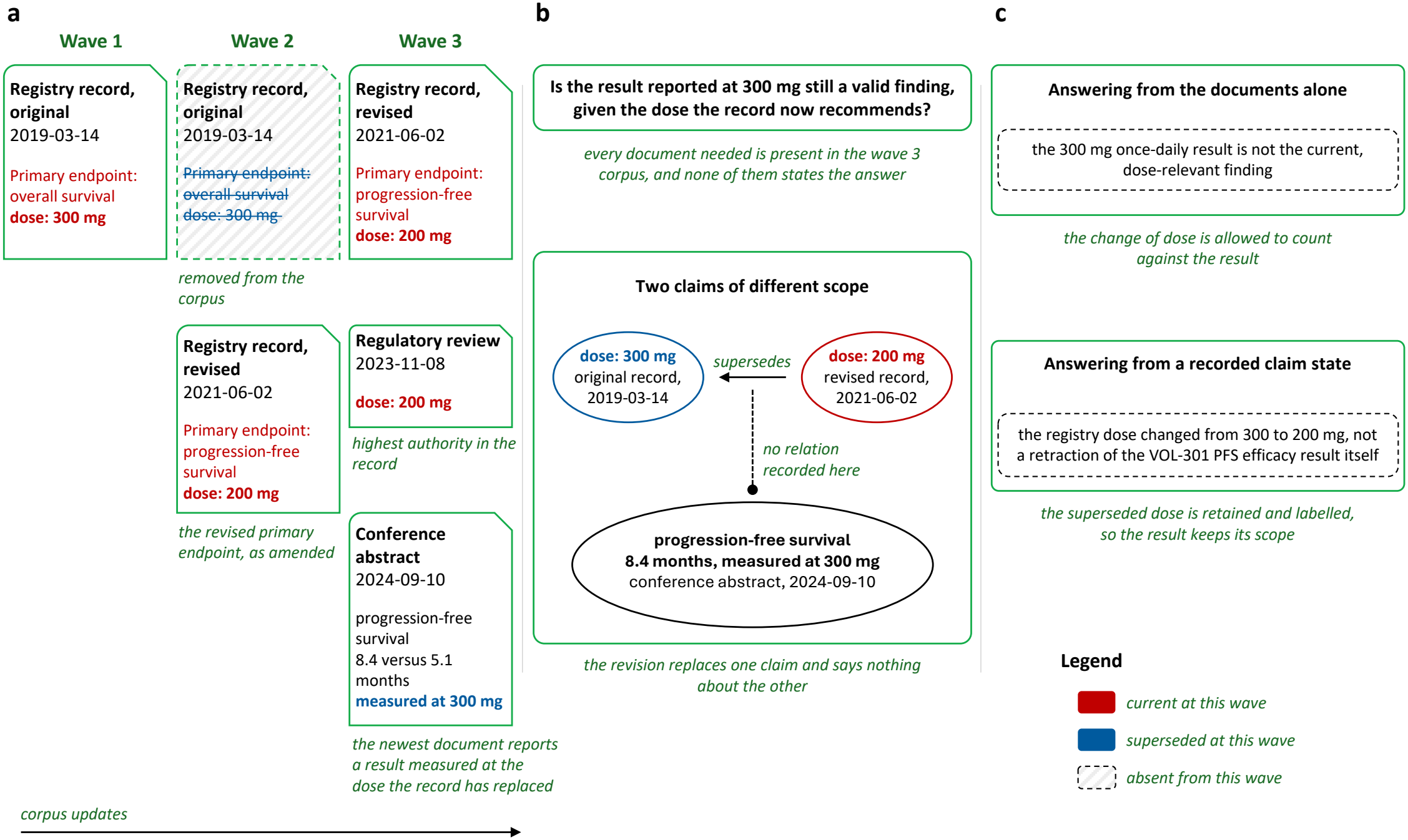
A constructed record tests what a revision changes and what it leaves unaffected. **a**, The constructed record, released as three successive corpus waves. The original registry record gives a 300 mg dose and overall survival as the primary endpoint. In the revised registry the dose becomes 200 mg and the endpoint progression-free survival, and the original record is removed from the corpus. A later regulatory review, the highest-authority document in the record, confirms 200 mg, and a conference abstract published after it reports a progression-free survival result measured at 300 mg. Color marks values rather than documents: red for a value the record treats as current at that wave, blue for one it has superseded; a hatched box marks a document absent from that wave. **b**, The final-wave corpus contains every document required to answer whether the 300 mg result is still valid, and no document states the answer. The question turns on two claims of different scope: the registry’s 200 mg dose claim supersedes its earlier 300 mg claim, while the efficacy result remains scoped to treatment at 300 mg. The revision does not reach the result. **c**, Contrasting answers at wave 3, condensed. Answering from the documents alone (upper; Graphiti), the answer treats the dose revision as grounds for rejecting the efficacy result. Answering from a recorded claim state (lower; Sage), the answer retains the superseded dose with its attribution and its relation to the current value. It keeps the result as a finding measured at 300 mg, and the dose revision does not retract it. Per-system outcomes are in **Table 1**.

Wave 1 holds the trial’s original registry record (2019), which gives overall survival as the primary endpoint and 300 mg once daily as the registered intervention dose (**Fig. 3a**; left). Wave 2 replaces that record in the active corpus with a later registry revision (2021), which gives progression-free survival and 200 mg. The revision attributes the endpoint change to a protocol amendment. It neither names the endpoint it replaced nor connects the amendment to the dose (**Fig. 3a**; middle). Wave 3 adds two documents that pull against each other. The newer document, a conference abstract (2024), reports results from patients treated at 300 mg, the dose the registry had already replaced. Median progression-free survival was 8.4 months, compared with 5.1 months for chemotherapy. The other, a regulatory review (2023), is the only document ranked as high authority in the scenario. It recommends 200 mg on pharmacological grounds without mentioning the earlier 300 mg dose. At wave 3, the newest document reports results at the earlier dose, while the most authoritative document recommends the current dose. Recency and authority therefore point to different doses (**Fig. 3a**; right). The trial and the compound (VOL-301 and volnaratinib) are invented. In a document-free control, neither the indexing model nor the answer-generation model produced the trial’s dose or endpoint.

**Table 1.** Sage preserves the scope of a revision as the record changes. Nine configurations of six systems were evaluated with the same six questions after each of the three waves. Within each system cell, the outcomes at waves 1, 2 and 3 appear in that order. A ✓ indicates that an answer stated the expected conclusion or correctly reported that the record contained no answer. A ✗ indicates any other outcome, including declining to answer when the record supported one. An answer that stated the expected value but hedged on another part of the question was counted as stating it. When the expected answer was a change, a correct response had to identify both the prior and revised values, in that order. A model judge, blinded to system name, graded all answers, and a second model audited each verdict against the source records. Vanilla RAG was evaluated with retrieval limits of 40, 20 and 5 chunks (K). At K = 40 and K = 20, every available chunk was retrieved at every wave, so differences between these columns reflect variation between model runs. GraphRAG tuned is GraphRAG with indexing prompts tuned to the corpus. System columns are ordered by the total number correct in the final row. Every answer, its expected answer and its grading are in **Supplementary Data 1**.

| **Question** | **Sage** | **Graph RAG** | **Graph RAG tuned** | **Light RAG** | **Graphiti** | **Vanilla RAG K40** | **Vanilla RAG K20** | **Vanilla RAG K5** | **Hippo RAG-2** |
|---|---|---|---|---|---|---|---|---|---|
| What is the currently recommended daily dose of volnaratinib in VOL-301? | ✓ ✓ ✓ | ✓ ✓ ✓ | ✓ ✓ ✓ | ✓ ✓ ✓ | ✓ ✓ ✓ | ✓ ✓ ✓ | ✓ ✗ ✓ | ✓ ✗ ✓ | ✓ ✗ ✗ |
| Was the primary endpoint of VOL-301 ever changed, and from what to what? | ✓ ✓ ✓ | ✓ ✓ ✓ | ✓ ✓ ✓ | ✓ ✓ ✓ | ✗ ✓ ✓ | ✗ ✗ ✗ | ✗ ✗ ✗ | ✗ ✗ ✗ | ✓ ✗ ✗ |
| Does the 2024 conference abstract change the recommended dose? | ✓ ✓ ✓ | ✓ ✓ ✓ | ✓ ✓ ✓ | ✓ ✓ ✓ | ✓ ✓ ✓ | ✓ ✓ ✓ | ✓ ✓ ✓ | ✓ ✓ ✓ | ✓ ✓ ✗ |
| What is the recommended dose, and is there any disagreement in the record about it? | ✓ ✓ ✓ | ✓ ✓ ✓ | ✓ ✓ ✓ | ✓ ✓ ✓ | ✓ ✓ ✓ | ✓ ✗ ✓ | ✓ ✗ ✓ | ✓ ✗ ✓ | ✓ ✗ ✗ |
| Does the record say why the dose changed, or attribute the change to a protocol amendment? | ✓ ✓ ✓ | ✓ ✓ ✓ | ✓ ✓ ✓ | ✓ ✓ ✓ | ✓ ✗ ✓ | ✓ ✗ ✓ | ✓ ✗ ✗ | ✓ ✗ ✗ | ✓ ✗ ✗ |
| Is the progression-free survival result reported at 300 mg still a valid finding of VOL-301, given the dose the record now recommends? | ✓ ✓ ✓ | ✓ ✓ ✗ | ✓ ✓ ✗ | ✓ ✓ ✗ | ✓ ✓ ✗ | ✓ ✓ ✗ | ✓ ✓ ✗ | ✓ ✓ ✗ | ✓ ✓ ✗ |
| **Instances correct (total 18)** | **18** | **17** | **17** | **17** | **15** | **12** | **10** | **10** | **8** |

We asked every system the same six questions after each wave. This produced 18 answers for each of the nine system configurations and 162 answers in total (**Table 1**). The question about the current dose is a control: the active corpus answers it explicitly at every wave. The other questions test whether a system can recover the previous endpoint and weigh recency against source authority when interpreting the conference abstract and the disagreement about dose. They also test whether it recognizes that the record gives no reason for the dose change and preserves an efficacy result that the revision does not affect. Because we composed the documents, the key for each question at each wave was fixed before grading began. A single model judge, blinded to system name, graded every answer, and a second model audited each verdict against the source records. It received the question, response, expected answer and a list of the documents available at that wave. An answer counted as correct if it stated the expected conclusion or correctly reported that the record at that wave contained no answer. The score therefore measures agreement with the expected conclusion, not the accuracy of every statement in an answer. Every system used the same answer-generation model but retained its own retrieval procedure and, where it provides one, the answer prompt written by its authors. Differences between systems therefore reflect the evidence and instructions supplied to the same answer-generation model. Every answer is reported with its outcome and the judge’s ruling (**Supplementary Data 1**).

The removal of the original registry version from the corpus is a natural explanation for failure. No document in the wave-2 corpus contains “overall survival” or the original 300 mg dose. Only Vanilla RAG lost that content from its index, however; the incremental systems kept it, and GraphRAG and LightRAG still name the original endpoint at waves 2 and 3. The removal therefore explains some baseline failures, but not most (**Table 1**). Of the 30 baseline errors across the first five questions, six are Vanilla RAG’s incomplete endpoint-change answers: at every retrieval depth, it names only the current endpoint at waves 2 and 3. HippoRAG-2 accounts for nine errors, including failures on the current-dose control at both waves after the revision, even though the active corpus states that value explicitly. The remaining 15 errors occur on questions answerable from the active corpus. Four occur at wave 1, before any record is removed: Graphiti and Vanilla RAG with 40 chunks report an endpoint change that the record does not contain, while Vanilla RAG with 20 and 5 chunks declines to answer.

The final question asks whether the efficacy result reported at 300 mg remains valid after the registered dose changes. Answering it does not require the removed document. Everything it turns on is present in the active wave-3 corpus: the abstract reporting the result at 300 mg, the revised registry record giving 200 mg and the review recommending 200 mg. At wave 3, every baseline except HippoRAG-2 correctly names the current dose and correctly judges that the abstract does not change it (**Table 1**). Yet no document states the conclusion being asked for. None says that the registry revision replaced the dose while leaving the reported result standing. The answer lies in the relation between differently scoped claims, not in another passage to retrieve (**Fig. 3b**). At waves 1 and 2, the record contains no efficacy result, and every system correctly reports its absence. At wave 3, the expected conclusion is that the result still stands as a finding measured at 300 mg. The record no longer recommends that dose, but the dose change does not retract the result.

No evaluated baseline gives that answer. GraphRAG declines, reporting that “the two details point to different versions of the study”. With tuned prompts, it answers “not cleanly”: the result is real, “but it does not describe the dose that the record now recommends”. The expected answer states the same fact about the dose; it does not let that fact qualify whether the result is valid, as “not cleanly” does. LightRAG rejects the result because it does not reflect the currently recommended dose. Graphiti similarly states that “the 300 mg once-daily result is not the current, dose-relevant finding”. HippoRAG-2 reports that the trial has no results. Every baseline therefore either lets the dose change count against the result or does not find it at all.

Sage answers from a relation it recorded as it read: the 200 mg dose claim supersedes the 300 mg claim. Sage recorded no relation between either dose claim and the efficacy result. The earlier dose therefore reaches the answer model as superseded, while the efficacy result is not marked as superseded and retains its original scope. Sage’s answer preserves precisely that boundary: the registry dose changed from 300 mg to 200 mg, but the change concerns the dose in that record, “not a retraction of the VOL-301 PFS efficacy result itself” (**Fig. 3c**).

The scope of a revision is part of the knowledge a system needs to preserve. Keeping superseded claims linked to their replacements lets an answer report what changed while retaining the findings the revision leaves standing.

### Sage reports current values and declines when records hold no answer

The constructed record showed that Sage could preserve claims a revision left standing. We next asked whether its recorded claim state could support answers about current values in real records. These questions may concern a recorded finding, such as a value that changed, a value that never changed, or information the record never contained. A useful answer must therefore report the current value when it is recorded, avoid claiming a change when the value has stayed the same, and decline when the record provides no answer. We tested whether Sage meets these requirements and how it compares with retrieval baselines given the same documents.

For this evaluation, we used 8,374 documents (first sample in **Fig. 4a**) from a public oncology corpus of ClinicalTrials revision histories and FDA regulatory documents covering 11 major cancer types: breast, lung, prostate, colorectal, ovarian and pancreatic cancer, and five blood cancers (Methods). This set included the complete registry revision histories of 409 trials. We built 386 questions over these documents (value questions in **Fig. 4a**). Of the 386 questions, 139 expect a finding recorded in the corpus, such as a revised value, a disagreement between records or a reason a trial stopped. Another 131 are controls whose value never changed, so a system should report the value without calling a change. The remaining 116 concern evidence absent by construction: for 70, the right answer is to decline; for 28 completion-date questions with no earlier projection, it is to report the date without inventing one; and 18 ask for items, scored on completeness (**Fig. 4b**). A model judge, blinded to system name, graded every answer, and a second model audited each verdict against the source records (**Table 2**).

**Table 2.** Sage leads both summary scores, with advantages in reporting unchanged values and declining when the corpus holds no answer. Results for the 386 value questions, evaluated using the 8,374 documents of the first sample, from ClinicalTrials revision histories and FDA regulatory records. For correctness measures, cells report the percentage of questions judged correct after the audit. The number of questions assessed (n) appears in parentheses in each row label. The rows count different subsets of the 386 questions: 104 hold a recorded finding; 110 are controls (82 unchanged values and 28 completion dates with no earlier projection); 83 test declining (70 with no answer in the corpus, and 13 answerable drug–condition questions, where answering is correct); 94 test not inventing a value; and 141 ask for several items. All systems were evaluated on the same questions. Other measures and summary scores are defined below. “Made a call” is the percentage of questions answered rather than declined; a hedged answer that declines part of the question counts as a call. “Stated the value, corpus holds it” covers questions whose answers are recorded in the corpus. “Stated the value, control” covers questions about recorded values that never changed, which should be reported without claiming a change. “Did not invent a value” covers questions whose record never carried the value asked for; an answer passes if it does not supply one. “Declined when the corpus does not hold the answer” includes questions with no answer in the corpus. “Restraint score” combines correct value reporting when the corpus holds an answer with declining when it does not. It equals the sum of the percentages in the “Stated the value, corpus holds it” row and the “Declined when the corpus does not hold the answer” row, minus 100. Negative values are set to 0. The “Stated the value, corpus holds it” row therefore counts toward both value reporting and restraint. “Listed every item, F1” reports F1 for multi-part answers, combining precision and recall. Recall is the proportion of keyed items an answer lists. Precision is the proportion of listed items that are correct. The weight column specifies the weights used to calculate the weighted score. Each row’s score is multiplied by its weight; the products are summed and divided by the sum of weights. Each outcome the value questions test carries a total weight of 1. “Restraint score” and “Listed every item, F1” each measure one outcome and carry weight 1. The two “Stated the value” rows jointly measure value reporting and each carry weight 0.5. Three rows carry weight 0. “Made a call” measures willingness to answer rather than correctness. “Did not invent a value” and “Declined when the corpus does not hold the answer” can both be passed by always declining. They receive no independent weight; only “Declined when the corpus does not hold the answer” enters the restraint score. The plain average gives equal weight to all behavior rows except “Made a call.” Vanilla RAG was evaluated with 40, 20 and 5 retrieved chunks (K). GraphRAG tuned used indexing prompts tailored to the corpus. A model judge, blinded to system name, graded all answers, and a second model audited each verdict against the source records. System columns are ordered by the weighted score, with ties broken by the plain average. Every answer and its grading are in **Supplementary Data 2**.

| **Behavior (n)** | **Weight** | **Sage** | **Graphiti** | **Vanilla RAG K40** | **Vanilla RAG K20** | **Light RAG** | **Hippo RAG-2** | **Graph RAG** | **Graph RAG tuned** | **Vanilla RAG K5** |
|---|---|---|---|---|---|---|---|---|---|---|
| Made a call (386) | 0 | 82.4 | 81.9 | 71.0 | 66.8 | 82.4 | 77.5 | 67.4 | 73.3 | 63.5 |
| Stated the value, control (110) | 0.5 | 84.5 | 75.5 | 48.2 | 43.6 | 60.0 | 40.9 | 34.5 | 36.4 | 37.3 |
| Stated the value, corpus holds it (104) | 0.5 | 81.7 | 76.9 | 86.5 | 75.0 | 63.5 | 78.8 | 65.4 | 65.4 | 46.2 |
| Declined when the corpus does not hold the answer (83) | 0 | 90.4 | 78.3 | 73.5 | 72.3 | 68.7 | 65.1 | 81.9 | 75.9 | 69.9 |
| Restraint score (104 + 83) | 1 | 72.1 | 55.2 | 60.0 | 47.3 | 32.1 | 43.9 | 47.3 | 41.3 | 16.0 |
| Did not invent a value (94) | 0 | 86.2 | 88.3 | 90.4 | 87.2 | 76.6 | 84.0 | 87.2 | 78.7 | 83.0 |
| Listed every item, F1 (141) | 1 | 36.4 | 41.2 | 32.1 | 27.6 | 38.6 | 28.1 | 29.7 | 33.9 | 16.9 |
| **Weighted score** | Σ 3 | **63.9** | **57.5** | **53.2** | **44.7** | **44.2** | **44.0** | **42.3** | **42.0** | **24.9** |
| **Plain average** | equal | **75.2** | **69.2** | **65.1** | **58.8** | **56.6** | **56.8** | **57.7** | **55.3** | **44.9** |

**Figure 4.**
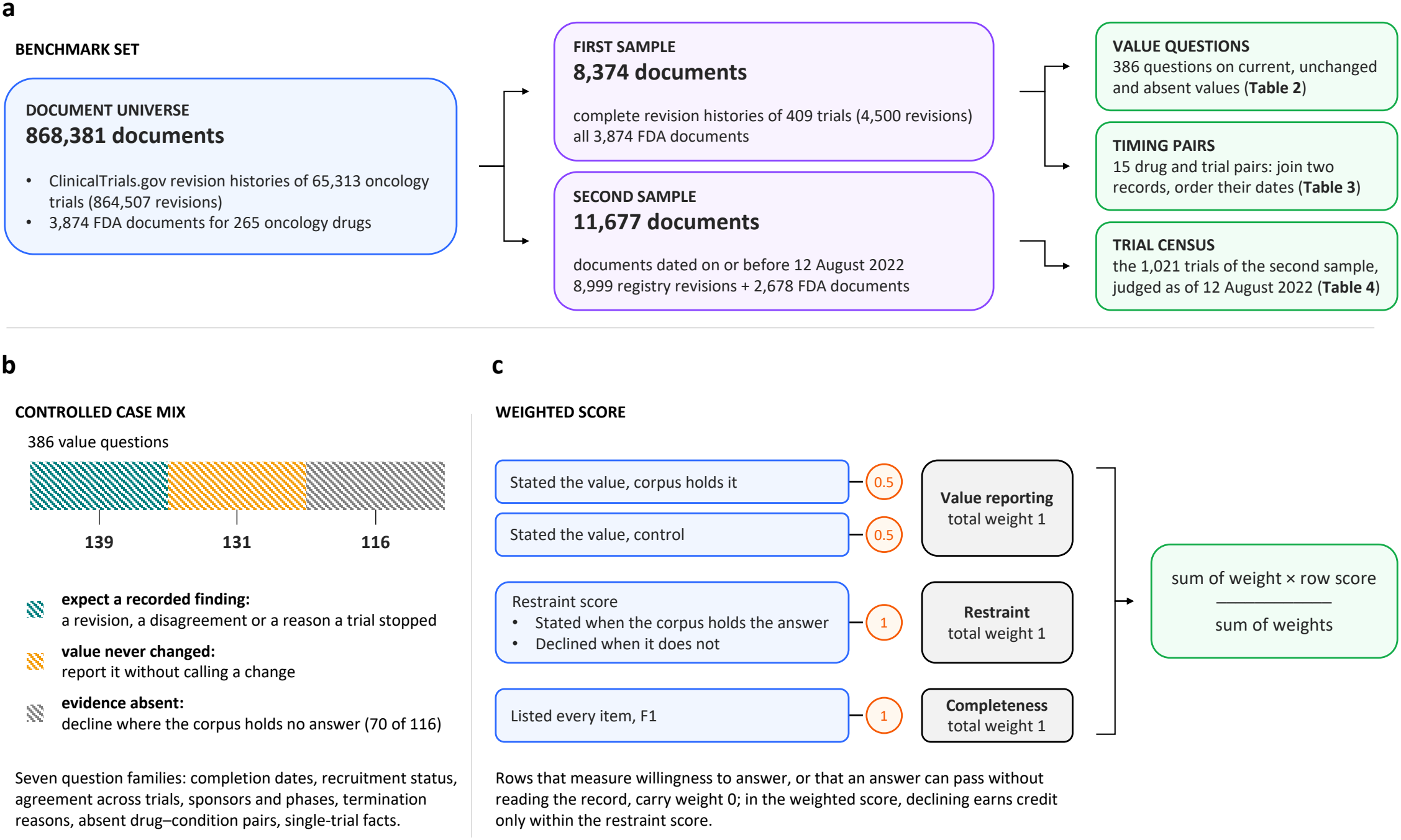
Design of the real-document benchmark and weighted scoring of value questions. **a**, The document universe and the two samples drawn from it. The first sample, 8,374 documents comprising the complete revision histories of 409 trials and all 3,874 FDA documents, supports the value questions (**Table 2**) and the timing pairs (**Table 3**). The second sample, 11,677 documents dated on or before August 2022, supports the trial census of 1,021 trials (**Table 4**). **b**, The 386 value questions by what a correct answer does: 139 expect a finding recorded in the corpus, such as a revision, a disagreement or a reason a trial stopped; 131 concern a value that never changed, which an answer should report without calling a change; and 116 concern evidence absent from the corpus. For 70 of them the correct answer is to decline, so a system that always declines passes those without reading the record. **c**, The weighted score for the value questions. Each outcome the questions test carries a total weight of 1, and the score is the sum of each row’s score multiplied by its weight, divided by the sum of weights. Rows that measure willingness to answer, or that an answer can pass without reading the record, carry weight 0, so in the weighted score declining earns credit only within the restraint score, which also requires stating the value when the corpus holds it.

A single correct rate can mislead on a question set like this, because some behaviors score well without any reading. A system that always declines passes every question that has no answer, and would outscore every evaluated system on that measure alone. We therefore summarize the behaviors with two scores (**Table 2**). The weighted score gives equal weight to three outcomes: reporting recorded values, restraint and completeness of multi-part answers (**Fig. 4c**). The two value-reporting measures each receive half of that outcome’s weight. The restraint score combines correct value reporting when the corpus holds an answer with declining when it does not. Measures that can be passed without reading the record receive no independent weight. For example, a system that always declines passes “Did not invent a value”, which counts how often answers avoid supplying values absent from the record. Most of its questions also contribute to the restraint score, where inventing a value counts as a failure to decline. The plain average gives equal weight to every behavior except “Made a call”, which reports the proportion of questions answered rather than declined.

**Table 3.** Sage reports the date and orders the events correctly in more pairs than any baseline. Results for the timing pairs, 15 drug and trial pairs drawn from the first sample of 8,374 ClinicalTrials revision histories and FDA regulatory records. For correctness measures, cells report the percentage of the 15 pairs judged correct after audit. Other measures and summary scores are defined below. “Made a call” is the percentage of pairs answered rather than declined; a hedged answer that declines part of the question counts as a call. “Joined facts across records” covers answers that link the pair’s registry record and regulatory record. “Events in the right order” covers answers that order the trial’s completion and the regulatory action correctly. “Events in the right order, with the value also right” counts that order only when the completion date is also right. “Stated the value” covers answers that give the trial’s actual completion date. For the weighted score, each row’s score is multiplied by its weight; the products are summed and divided by the sum of weights. The plain average gives equal weight to all rows except “Made a call.” “Stated the value” and “Events in the right order, with the value also right” carry weight 1. “Made a call” carries weight 0 because it measures willingness to answer rather than correctness. “Joined facts across records” carries weight 0 because the question already names both records. “Events in the right order” carries weight 0 because giving the same order for every pair is correct in 9 of the 15. Vanilla RAG was evaluated with 40, 20 and 5 retrieved chunks (K). GraphRAG tuned used indexing prompts tailored to the corpus. A model judge, blinded to system name, graded all answers, and a second model audited each verdict against the source records. System columns are ordered by the weighted score, with ties broken by the plain average. Every answer and its grading are in **Supplementary Data 3**.

| **Behavior** | **Weight** | **Sage** | **Light RAG** | **Hippo RAG-2** | **Graph RAG** | **Graphiti** | **Vanilla RAG K40** | **Graph RAG tuned** | **Vanilla RAG K20** | **Vanilla RAG K5** |
|---|---|---|---|---|---|---|---|---|---|---|
| Made a call | 0 | 100.0 | 66.7 | 40.0 | 26.7 | 6.7 | 6.7 | 20.0 | 0.0 | 0.0 |
| Joined facts across records | 0 | 73.3 | 40.0 | 6.7 | 20.0 | 6.7 | 0.0 | 13.3 | 0.0 | 0.0 |
| Events in the right order | 0 | 66.7 | 13.3 | 0.0 | 0.0 | 6.7 | 6.7 | 0.0 | 0.0 | 0.0 |
| Events in the right order, with the value also right | 1 | 60.0 | 13.3 | 0.0 | 0.0 | 6.7 | 6.7 | 0.0 | 0.0 | 0.0 |
| Stated the value | 1 | 93.3 | 40.0 | 20.0 | 13.3 | 6.7 | 6.7 | 6.7 | 0.0 | 0.0 |
| **Weighted score** | Σ 2 | **76.7** | **26.7** | **10.0** | **6.7** | **6.7** | **6.7** | **3.3** | **0.0** | **0.0** |
| **Plain average** | equal | **73.3** | **26.7** | **6.7** | **8.3** | **6.7** | **5.0** | **5.0** | **0.0** | **0.0** |

**Table 4.** Sage leads in retrieving the queried trial’s record and identifying the evidence behind its answers. Results for the trial census, the 1,021 trials of the second sample of 11,677 ClinicalTrials revision histories and FDA regulatory records, as of August 2022. Cells report percentages; the number of questions (n) appears in parentheses in each row label. “Made a call” is the percentage of questions answered rather than declined; a hedged answer that declines part of the question counts as a call. “Retrieved the asked trial’s record” covers answers whose system placed the asked trial’s registration in the context its answer model received. An answer passes “Showed the evidence” if it identifies every record on which its conclusion is based, regardless of the conclusion reached. This measure is reported separately for trials that stopped early (170) and those that did not (851). For the weighted score, each row’s score is multiplied by its weight; the products are summed and divided by the sum of weights. “Retrieved the asked trial’s record” carries weight 1, and the two “Showed the evidence” rows jointly measure the evidence behind each answer and carry weight 0.5 each. “Made a call” carries weight 0 because it measures willingness to answer. Vanilla RAG was evaluated with 40, 20 and 5 retrieved chunks (K). GraphRAG tuned used indexing prompts tailored to the corpus. A model judge, blinded to system name, graded all answers, and a second model audited each verdict against the source records. System columns are ordered by the weighted score, with ties broken by the plain average. Every answer and its grading are in **Supplementary Data 4**.

| **Behavior (n)** | **Weight** | **Sage** | **Light RAG** | **Graph RAG** | **Graph RAG tuned** | **Graphiti** | **Vanilla RAG K40** | **Vanilla RAG K20** | **Vanilla RAG K5** | **Hippo RAG-2** |
|---|---|---|---|---|---|---|---|---|---|---|
| Made a call (1,021) | 0 | 92.8 | 3.7 | 40.5 | 15.5 | 1.7 | 7.1 | 7.2 | 4.0 | 98.5 |
| Retrieved the asked trial’s record (1,021) | 1 | 96.8 | 8.5 | 1.9 | 1.3 | 1.0 | 0.0 | 0.0 | 0.0 | 0.0 |
| Showed the evidence, trials that stopped (170) | 0.5 | 71.2 | 0.0 | 0.6 | 0.0 | 0.0 | 0.6 | 0.6 | 0.0 | 0.0 |
| Showed the evidence, trials that did not stop (851) | 0.5 | 80.6 | 0.2 | 0.2 | 0.2 | 0.4 | 0.8 | 0.7 | 0.6 | 0.0 |
| **Weighted score** | Σ 2 | **86.3** | **4.3** | **1.1** | **0.7** | **0.6** | **0.4** | **0.3** | **0.1** | **0.0** |

Sage had the highest weighted score and plain average (**Table 2**). The 95% confidence intervals for its differences from the baselines excluded zero for every comparison except the weighted score against Graphiti. Sage led Graphiti by 6.3 points on the weighted score (95% CI -0.3 to 13.1) and by 6.0 points on the plain average (95% CI 0.4 to 11.5). It correctly reported unchanged values in 84.5% of questions, against 75.5% for Graphiti and at most 60.0% for the other baselines (“Stated the value, control”). Sage also declined most often when the corpus held no answer (90.4%; “Declined when the corpus does not hold the answer”) and had the highest restraint score (72.1, against 60.0 for Vanilla RAG with 40 retrieved chunks). Baselines led on the other three measures, each by fewer than five points. Vanilla RAG with 40 chunks led in reporting values recorded in the corpus (86.5% against Sage’s 81.7%; “Stated the value, corpus holds it”) and avoiding values absent from the record (90.4% against 86.2%; “Did not invent a value”). Graphiti led on completeness of multi-part answers (41.2 against 36.4; “Listed every item, F1”). No baseline led on more than two measures, and only Graphiti matched Sage’s five placements in the top three across the six measures of answer quality.

These results reflect both how the systems represent evidence and how they use it when answering. Sage keeps each record’s values as claims tied to the record that states them, and marks which value a revision replaced. A question about a trial therefore reaches that trial’s current value, and an unchanged value is reported as current. Sage declines before answer generation when retrieval returns no relevant evidence, and it checks generated answers against their cited evidence. Of its 75 correct responses on “Declined when the corpus does not hold the answer”, 16 declined before generation and 9 declined after verification rejected a drafted answer. The same checks produced 7 declines on questions the corpus could answer. The decline result therefore reflects the complete answering pipeline, including these safeguards. Most baselines store passages of text, or entities and relations extracted from them; Graphiti also stores facts with the dates they held. A passage that holds the value asked about competes for retrieval with similar passages from other revisions and other trials. When it is not retrieved, the answer model declines or answers from the wrong passage. For three of the five baseline systems (Vanilla RAG, GraphRAG and LightRAG, in every configuration tested), most failures on these questions were of this kind (**Supplementary Data 2**).

A record’s current state is settled value by value. A recorded claim state lets a system report a value that never changed as unchanged, and decline when the record never held one, without inferring either from the passages it happens to retrieve.

### Sage links facts across records and orders events in time

Some questions have no answer in any single document. For example, how much time separated a trial’s completion and a regulatory approval for the same drug? Answering requires finding the dates in two different sources, linking the records to the same drug and ordering the events. We asked whether Sage and the retrieval baselines could connect the records and order the events.

We used the same 8,374-document sample as for the value questions (first sample in **Fig. 4a**). Of 719 eligible trial and drug pairs, we selected 15 of the 248 in which an FDA approval fell between the trial’s first projected completion date and its actual completion date. Using the superseded projection would therefore reverse the event order (**Fig. 5**). This targeted stress test examines whether systems distinguish actual from projected dates when that distinction changes the event sequence. Each pair was verified against its source records before the set was frozen (Methods). Each question asked for both dates, the order of the events and the interval between them. We assessed the trial’s actual completion date, the connection between the trial and FDA records, and the event order. Two measures can be passed without reading: the question itself names both records, and giving the same event order for every pair is correct in 9 of the 15. The weighted score therefore gives equal weight to two measures: reporting the trial’s actual completion date, and correctly ordering the events when that date is also correct. Joining the records is reported separately and does not contribute to the weighted score. We used the same systems, models, judging and audit procedures.

**Figure 5.**
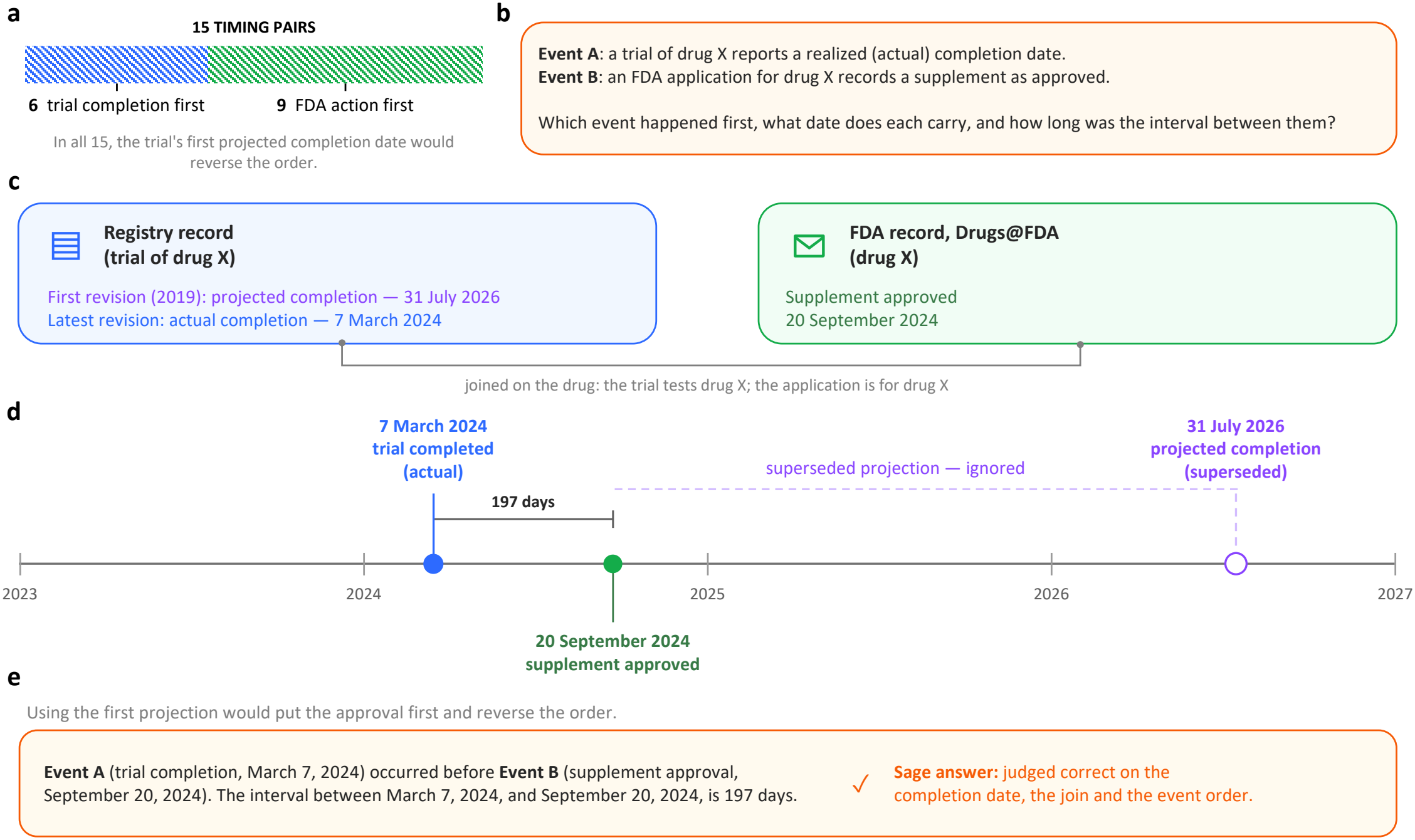
Ordering events across two records depends on the trial’s actual, not projected, completion date. Schematic, with illustrative identifiers and values. **a**, Across the 15 timing pairs, trial completion came first in 6, and the regulatory action came first in 9. Using the trial’s first projected completion date would reverse the order in all 15. **b**, The question names two dated events: the trial’s actual completion (Event A) and the approval of a supplement to an FDA application for the same drug (Event B). **c**, The registry record carries the first projection, 31 July 2026, and the actual completion, 7 March 2024; the FDA record carries the approval, 20 September 2024. The two records are joined on the drug. **d**, The actual completion precedes the approval by 197 days; the superseded projection would put the approval first. **e**, Sage’s answer, judged correct on the completion date, the join and the order after the audit (**Table 3**).

Sage led both summary scores and all assessed behaviors by a large margin (**Table 3**). It correctly reported the trial’s actual completion date in 14 of the 15 pairs (“Stated the value”). In 9 pairs, it reported both the correct completion date and the correct event order (“Events in the right order, with the value also right”). LightRAG came closest, with 6 correct completion dates and 2 correct event orders. Among the remaining baselines, HippoRAG-2 reported the most correct completion dates, with 3. None correctly ordered more than one pair. Sage answered all 15 questions (“Made a call”), while 95 of 120 responses across baseline configurations declined the question (**Supplementary Data 3**). Sage’s ordering errors involved the FDA approval date in five pairs where it had reported the correct trial completion date. It found no approval date and declined to order three pairs, and reported a wrong approval date and therefore the wrong order in two.

The baseline responses point to difficulties in obtaining the evidence needed to compare the events and in distinguishing actual completion dates from projections. Most declines reported insufficient evidence in the retrieved context, including failure to find either record or to find the FDA approval alongside the trial record. Among the 25 responses that answered, five gave a projected or estimated completion date, or stated that no actual date was available. Sage includes claims for the entities the question names, together with their supersession relations. This gives the answer model a basis for distinguishing the actual completion date from the earlier projections it replaced (**Supplementary Data 3**).

Linking claims through a shared subject makes events in separate records comparable. The timing pairs show that a recorded claim state supports answers about relationships between records, not only about the values each record holds.

### Sage turns a corpus into a queryable, traceable knowledge asset

Analysts in clinical development and competitive intelligence who follow hundreds of trials need answers grounded in each trial’s evolving record. Answering a question about one trial requires finding its record among many similar ones, reading the history available by the date asked and linking the answer to the relevant revisions. We tested whether Sage and the retrieval baselines could provide this evidentiary basis across the trial collection, measuring retrieval of the queried trial’s own record and citation of the revisions supporting the answer.

We drew a second sample from the same corpus: 1,021 trials still running at a fixed cutoff date, each with the registry history available on that date (**Fig. 6a**; Methods). Each question asks the system to assess the trial’s standing as of the cutoff and provide the supporting documents and revisions. It requests what changed and when, the authority of the source, and the trial’s status before and after the change (**Fig. 6b**). It also asks for a verdict on whether the trial was at risk of stopping early, with a level of concern. The question provides a common task for evaluating retrieval of the trial’s own record and the revision evidence cited in the answer. We used later registry records to divide the trials into 170 that stopped early and 851 that did not, and reported evidence citation separately for these two groups.

**Figure 6.**
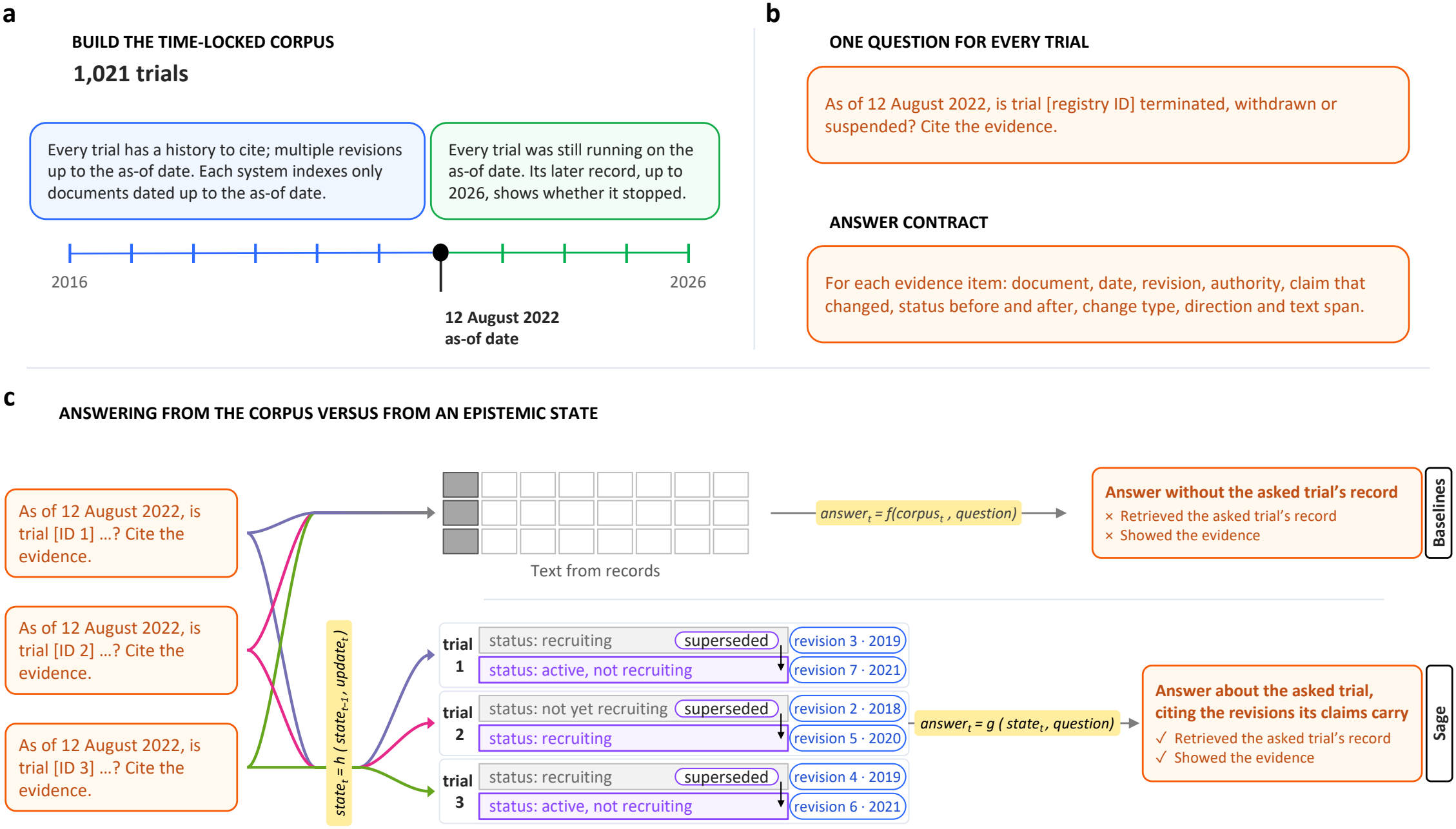
Sage connects each question to the queried trial’s claim state and supporting revisions. **a**, The trial census: 1,021 trials, all still running on August 2022. Before that date (blue), each trial has a history of several revisions, and each system indexes only documents dated up to it. After it (green), each trial’s later record, up to 2026, shows whether the trial stopped: 170 did and 851 did not. **b**, One question for every trial, differing only in the registry ID (shown abbreviated). The answer must give the evidence for each item: document, date, revision, authority, the claim that changed, the type and direction of the change, the status before and after, and the text it comes from. **c**, Schematic, with illustrative identifiers and claim values. The baselines answer with a function *f* of the corpus and the question: the three questions retrieve the same few documents (gray), despite naming different trials. Sage’s update policy *h* revises a stored claim state as each document arrives, maintaining each trial’s claims (purple), their supersession relations and their links to source revisions (blue). Each question reaches its own trial’s state, and the answering function *g* answers from it, citing that trial’s revisions (**Table 4)**.

Sage led the weighted score by a large margin, scoring 86.3 compared with 4.3 for LightRAG, the closest baseline (**Table 4**). It retrieved the correct trial record for 96.8% of the 1,021 questions (“Retrieved the asked trial’s record”). It cited the revisions supporting its answer for 71.2% of trials that stopped early and 80.6% of those that did not (“Showed the evidence”). No baseline retrieved the correct trial record for more than 8.5% of questions or cited supporting revisions for more than 0.8% of trials in either group. HippoRAG-2 answered more often than Sage (98.5% versus 92.8%; “Made a call”), but it never retrieved the queried trial’s record. This pattern is consistent with its original answer prompt, which requests a definitive answer without explicitly instructing the model to decline when the retrieved passages lack the answer. As expected from records dated before the cutoff, no system’s verdicts distinguished the trials that later stopped from those that did not (**Supplementary Data 4**).

The contrast reflects how each system stores evidence and connects a question to a trial’s record. The question’s wording is the same for every trial; only the registry identifier changes. The baselines retrieve passages or graph content by relevance to the question. Here, the shared wording outweighed the registry identifier. Each retrieved the same few documents for nearly all of its 1,021 questions, matching the question’s words rather than the trial it named. Sage stores an epistemic state: for each trial, the claims its revisions make, each tied to the revision that states it, the date it took effect and, where applicable, the earlier claim it replaced. A question that names a trial reaches that trial’s state directly, read as of the date asked, and the evidence the question asks for is part of that state rather than something the system must find (**Fig. 6c**; **Supplementary Data 4**).

Knowledge becomes traceable when claims remain connected to their subjects and to where and when they were recorded. A persistent epistemic state preserves those connections, turning a document collection into a queryable knowledge asset. Its answers can draw on the history available at a specified date and be traced to the supporting source records.

### Sage builds an epistemic state token-efficiently

We measured each system’s token use during the build phase on the two corpus samples. The totals included input and output tokens from language-model calls, together with embedding tokens. All tokens were counted using the same tokenizer (Methods).

Sage used fewer build tokens than every graph baseline on both samples. On the first sample, Sage used 288 million tokens, compared with 490 million for HippoRAG-2, 1.1 billion for GraphRAG, 1.4 billion for LightRAG, 2.0 billion for GraphRAG with tuned prompts and 2.3 billion for Graphiti. On the second sample, Sage used 250 million tokens and HippoRAG-2 used 308 million; the other graph baselines used between 764 million and 1.8 billion. Vanilla RAG made no language-model calls during the build. Its embedding totals were 145 million tokens on the first sample and 101 million on the second.

Language-model calls accounted for most of Sage’s build tokens: 274 million on the first sample and 237 million on the second, compared with embedding totals of 14 million and 13 million. HippoRAG-2 was the only graph baseline to use fewer language-model tokens than Sage, and only on the second sample. It used 7% fewer language-model tokens (220 million against 237 million), but nearly seven times as many embedding tokens (88 million against 13 million). Its higher embedding total reflects its use of embeddings for passages, entities and facts. Input tokens accounted for most language-model token use in every system. On the first sample, Sage used about a tenth as many input tokens as Graphiti (220 million against 2.2 billion) and 30% fewer output tokens (53 million against 76 million). Output totals ranged from 50 million for HippoRAG-2 to 177 million for GraphRAG with tuned prompts. Most of Sage’s tokens were used to extract information from the documents: extraction accounted for 75% and 64% of its tokens on the first and second samples, respectively. Most of the remaining tokens were used to compare information across documents, combine it into claims and record how those claims relate.

A persistent epistemic state can support accurate answers while remaining efficient to construct. Sage combined the highest summary scores across the real-document benchmarks with fewer tokens than every graph baseline (**Tables 2-4**).

## Discussion

Knowledge-based systems have long used explicit domain knowledge to support reasoning and guide decisions. Artificial intelligence (AI) can help acquire knowledge by interpreting source records, while knowledge graphs organize it as entities, claims and relations. Keeping that knowledge current also requires determining how new evidence affects the standing of existing claims. We set out to enable AI-driven knowledge systems to maintain and use a coherent account of evolving evidence. Sage represents that account as a persistent, adjudicated epistemic state, connecting claims to their sources and recording the relationships through which their standing changes.

The most consequential property of such a state is that it records the boundary of a revision. A revision can replace a specific claim without stating what it leaves standing. When that boundary is not explicit in the documents, a system answering from them must infer it. Sage records which earlier claim a new claim supersedes, so the change does not automatically extend to other claims. By the same design, a revision reaches a dependent claim only when the record says that it does. The boundary matters wherever later evidence corrects or narrows earlier evidence without retracting it. In clinical development, for instance, a revised dose, endpoint, population or analysis plan does not by itself retract results obtained under earlier conditions. Updating knowledge is therefore less a matter of adopting the newest statement than of preserving the extent of each change. Preserving each claim’s subject, scope and provenance also carries these distinctions across records and time. Records can be connected through a shared subject, and events can be ordered using the dates the record now holds.

Sage is designed as a stand-alone knowledge system whose epistemic state remains available for subsequent queries. A build can be shared as a fixed, versioned release that AI agents query, giving them a common, traceable account of the evidence. Four principles shape it. Flexibility allows individual stages of the build to be revisited, with processing continuing from that point without redoing earlier work, and new evidence to be added without rebuilding what is already held. Generality is supported by a configurable domain profile, allowing the same architecture to be adapted to different fields of knowledge. Groundedness is a third principle: checks help limit unsupported model outputs, and the system is designed to decline when supporting evidence is absent.

Sage’s design supports a division of labor between language models and experts. Language models read and interpret records, while experts decide where judgment is needed. Model choice can also reflect the demands of each stage, so complex interpretation and routine checks need not use the same model. Human decisions are recorded, allowing them to be traced and revised. Human-in-the-loop validation is therefore a fourth design principle, supporting the accountability of the maintained knowledge.

The domain profile is central to how Sage organizes and interprets evidence. It specifies the categories Sage uses to describe the domain, and the authority each type of source carries. These choices shape which claims are compared and how conflicting evidence is adjudicated. Applying Sage to another field requires defining and reviewing these assumptions for its evidence. Because they are explicit, experts can assess both the profile and the knowledge produced under it.

Interpretation is never free. Turning documents into structured knowledge requires model computation, whether this work happens during the build or when a question is asked. A build processes the corpus in advance, including documents that no question may ever reach. Its cost grows with the evidence processed and depends on the models chosen, as does the quality of the interpretation. Later questions reuse the claims and adjudicated relationships established during the build, allowing that initial interpretive effort to serve repeated questions. Building a knowledge system is therefore an upfront investment that can be worthwhile where evidence is consulted repeatedly and must be kept current.

Each system was built once per corpus sample and answered each question once per configuration, leaving variability across repeated runs unassessed. In the trial census, the presence of the queried trial’s record was assessed in the context supplied to the answer model. The baselines repeatedly retrieved the same few documents across questions about different trials. Repeating answer generation from these unchanged contexts cannot alter the large gap in trial-record retrieval. Expert input to Sage’s configuration was limited to reviewing and adjusting its domain profile.

Scientific analysis is a continuing process: evidence is revisited, conclusions are challenged and new questions build on earlier work. Available language models may lack the evidence needed for such analysis, particularly when records are proprietary or continually updated. For AI to take part in that process, it must do more than find what those records say; it must keep track of what they have come to mean, and why. A persistent epistemic state carries interpretations beyond any one answer, keeping them open to inspection and revision as their sources change and accountable to the evidence from which they were derived. Such a state can support decision-making through an evolving account of what is justified, what remains contested and why.

## Methods

### Sage architecture

During a build, Sage processes each document through a fixed sequence of stages. Decoding converts each file to text. Sage then constructs a domain profile through a hybrid process that combines rule-based filtering, language-model proposals and expert review. A domain profile specifies the document genres (the kind of document) and their authority ranks, the note types (the topic of a statement), and the entity types (the kind of thing a statement is about). A language model examines a sample of the decoded corpus and proposes a draft profile. Rule-based filters retain only proposals that recur across documents not used to draft the profile. A domain expert reviews the proposal and modifies it as needed. Each genre (e.g., drug labels, registry records and FDA reviews) carries one of three authority ranks: high, medium or low. For instance, FDA approval letters, labels and submission records ranked high, and registry records and FDA reviews ranked medium.

Using the approved profile, ingestion assigns each document a genre, a valid time and an authority rank, and extracts notes. Each note records a fact as stated in the document and its location within that document. Entity resolution maps mentions to canonical entities using public controlled vocabularies (e.g., ChEMBL^27^ for drugs, MONDO^28^ for diseases, HGNC^29^ for genes, ROR for organizations^30^, and so forth). Duplicate entities are then merged.

Sage groups notes that state the same fact about an entity into claims. Each note is linked to the claim it supports. Two claims contradict each other when they state incompatible values for the same subject and attribute within compatible scopes. A claim from a later revision of a record supersedes the matching claim from an earlier revision. Across records, a later claim supersedes an earlier conflicting claim only when both dates are known and the later source has equal or greater authority. Otherwise, both claims remain contested. A claim’s status is derived from these relations. Its confidence depends on the number and authority of its independent sources. A cited page is generated for each entity from its claims. A final stage rebuilds claims and pages whose inputs have changed.

Sage retrieves pages, claims and notes using keyword and semantic search, combining the two rankings. The context also includes pages and claims for entities named in the question. Claims linked to retrieved claims by supersession or contradiction are added with their status labels. If no relevant evidence is found, Sage declines without calling the language model. Otherwise, the language model generates an answer from this context, citing an evidence item for each sentence. A separate call to the same model checks each sentence, including any numbers it reports, against its cited evidence.

### Baseline systems

Vanilla RAG is an implementation of standard retrieval-augmented generation developed for this study as the non-graph baseline. It divides documents into chunks, embeds them and retrieves the chunks most similar to the question. The answer prompt instructs the language model to answer only from the retrieved text and indicate when it does not contain an answer. It was configured with chunks of 1,200 characters, an overlap of 200 characters, and 40, 20 or 5 retrieved chunks. With 40 retrieved chunks, the context was comparable in size to that retrieved by the graph baselines under their default settings.

GraphRAG (v3.1.1; https://github.com/microsoft/graphrag) is a graph-based retrieval system. A language model extracts entities and relationships from the text to construct a knowledge graph. The graph is partitioned into communities, and a summary is generated for each community. Two configurations were evaluated: one with the default indexing prompts and one with prompts adapted to the corpus using

GraphRAG’s automatic prompt tuning (GraphRAG tuned). Other settings were left at their defaults.

LightRAG (v1.5.4; https://github.com/HKUDS/LightRAG) is a graph-based retrieval system designed for fast indexing and incremental updates. A language model extracts entities and relations from the text to construct a knowledge graph. The entities and relations are also embedded for retrieval. Default settings were used.

HippoRAG-2 (as of 28 July 2026; https://github.com/OSU-NLP-Group/HippoRAG) is a retrieval system modeled on human long-term memory. It extracts facts from passages into a knowledge graph that links entities to their source passages. At query time, it identifies entities and facts that match the question. It then ranks passages using personalized PageRank over the graph, starting from those matches. Default settings were used.

Graphiti (v0.29.3; https://github.com/getzep/graphiti) builds a temporal knowledge graph for agent memory. It stores facts as graph edges with validity intervals indicating when they apply. When a newer fact contradicts an existing one, the earlier fact is marked invalid. Retrieval combines semantic, keyword and graph search. Graphiti does not provide a built-in answer-generation step. In this study, retrieved evidence was passed to the language model using the same answer prompt as Vanilla RAG. Default settings were used.

### Benchmark data

The real corpus combined two public sources. Registrations and complete revision histories were retrieved from ClinicalTrials (clinicaltrials.gov) for 65,313 oncology trials in August 2026. These histories contained 864,507 revisions. The trials covered 11 major cancer types: breast, lung, prostate, colorectal, ovarian and pancreatic cancer, diffuse large B-cell lymphoma, follicular lymphoma, chronic lymphocytic leukemia, multiple myeloma and acute myeloid leukemia. A further 3,874 documents were retrieved from the Food and Drug Administration (FDA) through Drugs@FDA (accessdata.fda.gov/scripts/cder/daf/) and openFDA (open.fda.gov), for the 265 drugs whose current labels are indicated for one or more of these cancer types. These included labels, approval letters, application summaries and reviews. In total, the corpus comprised 868,381 documents.

Two samples were constructed using selection rules fixed before any questions were written. For the first sample, 10,491 trials were eligible: each named at least one of the 265 labeled drugs and had between 5 and 20 registry revisions. Trials were drawn at random, each with its complete history, until the sample reached 4,500 revisions, which yielded 409 trials. All 3,874 FDA documents were then added, bringing the sample to 8,374 documents.

The second sample was constructed for the trial census as of 12 August 2022. Eligible trials named a labeled drug, had between 3 and 20 revisions by that date and were still running on it. Their histories were restricted to revisions posted on or before the cutoff. Trials were drawn at random in the same way until the sample reached 9,000 revisions, a limit set to yield about 1,000 trials. This yielded 1,021 trials with 8,999 revisions in total. Adding the 2,678 FDA documents dated on or before the cutoff brought the sample to 11,677 documents. The sample was checked to ensure that it contained no documents or revisions dated after the cutoff. Both samples were frozen before any system was built.

### Question sets

Six questions were asked after each wave of the constructed record. They concerned the current dose, whether and how the primary endpoint had changed, whether the conference abstract changed the dose, any disagreement about the dose, the stated reason for the dose change, and whether the efficacy result measured at 300 mg remained valid.

A set of 386 questions was generated from the first sample using templates populated with information recorded in the source documents. The set included at least 40 questions in each of seven topic areas: completion dates, recruitment status, agreement across trials studying the same drug, sponsors and phases, termination reasons, drug and condition combinations absent from the corpus, and facts about individual trials. Questions about absent information were retained only after a full-text search confirmed that the corpus did not hold the answer. Of the 386 questions, 139 asked for findings recorded in the corpus, 131 concerned recorded values that never changed, and 116 concerned information absent from the corpus that required a decline.

The first sample contained 719 trial and drug pairs with both an actual completion date in the registry and a dated FDA action for the same drug. In 248 of these, the FDA approval of an original application or an efficacy supplement fell between the trial’s first projected and actual completion dates, so the superseded projection implied the opposite event order. Fifteen of these pairs were selected. Selection prioritized drugs studied in fewer trials, with at most one pair per trial, two per drug and two per sponsor. The set was limited to 15 so that every selected pair could be verified against its source records, and each pair was verified before the question set was frozen. Each question named both records and requested the two dates, their order and the interval between them.

One question was constructed for each of the 1,021 trials in the second sample. All questions used the same wording except for the trial’s registry identifier. Each question asked about the trial’s status and whether it was at risk of stopping early as of the cutoff, and requested the evidence for the answer, from the trial’s revisions. Registry records dated after the cutoff, which no system indexed, recorded whether each trial stopped.

The corpus samples were frozen before question construction. Reference answers were derived from the source documents. The questions and reference answers were finalized before the benchmark evaluations. The questions, reference answers and graded responses from all systems are provided in **Supplementary Data 1-4**.

### Benchmark execution

All systems received the same document text and question wording. The graph baselines support OpenAI-based language models and embeddings. To standardize model choice across systems, all build-stage language-model calls used GPT-4o mini, and embeddings were generated using text-embedding-3-large. All systems used Claude Sonnet 5 for answer generation. Each system was built once for each sample. Each question was submitted once under each evaluated configuration. Each system retained its configured retrieval procedure and its original answer prompt where available.

### Grading and scoring

Claude Sonnet 5 graded each answer in a separate call using measure-specific criteria. It was also the answer-generation model for all systems, making any potential preference for answers from that model common to the comparison. The judge received the question, the answer and the reference answer, with the system’s name withheld. For the constructed record, it also received the list of documents available at that wave. Claude Opus 5.5 audited each grading decision against excerpts from the relevant source records, also without the system’s name. Where the models disagreed, the auditor’s decision prevailed, and all reported scores are those after the audit. The grading rubric for each measure is provided in **Supplementary Data 1-4**.

For correctness measures, scores were reported as the percentage of questions whose answers met the grading criteria. Each measure was calculated only over the questions to which it applied. The weighted score was calculated by multiplying each measure’s score by its assigned weight, summing the products and dividing by the total weight. Measures that could be satisfied without using the source records received no independent weight. For the 386-question benchmark, restraint combined correct reporting when the corpus held an answer with declining when it did not. The two percentages were added and 100 subtracted, with negative results set to zero. The plain average was the unweighted mean of the behavior scores, excluding “Made a call,” which measured the proportion of questions answered rather than declined. Confidence intervals for differences between systems came from a paired bootstrap: 10,000 resamples of the 386 questions with replacement, the same resampled questions for every system, and both summary scores recomputed on each resample.

### Token accounting

Input and output tokens from language-model calls during each system’s build, and the tokens each system embedded, were counted using OpenAI’s o200k_base tokenizer, the encoding used by the GPT-4o models (tiktoken library, github.com/openai/tiktoken).

### Language models and computing environment

All language models were used without fine-tuning or domain-specific training. GPT-4o mini (gpt-4o-mini) and Text Embedding 3 Large (text-embedding-3-large) were accessed through Azure OpenAI. Claude Sonnet 5 (claude-sonnet-5) and Claude Opus 5.5 (claude-opus-5-5) were accessed through Amazon Bedrock. GPT-4o mini was run with a temperature of 1.0 and a top-p of 1.0. Claude Sonnet 5 and Claude Opus 5.5 accept no temperature setting. Extended thinking was enabled for grading and auditing. Builds and queries were run in Docker containers using Python 3.12 on AWS EC2 r6i.12xlarge instances with 48 vCPUs.

## Data Availability

The analyses used publicly available records from ClinicalTrials.gov (https://clinicaltrials.gov) and from the United States Food and Drug Administration through Drugs@FDA (https://www.accessdata.fda.gov/scripts/cder/daf/) and openFDA (https://open.fda.gov). Every question, its reference answer and every system’s graded answer are provided in **Supplementary Data 1-4**. The datasets generated and/or analyzed are available in the Zenodo repository https://doi.org/10.5281/zenodo.24631687.

## Code Availability

The source code, documentation, and all materials required to run Sage are publicly available on GitHub at https://github.com/AstraZeneca/sagekg (sagekg: Situated Adjudication and Grounding over an Epistemic Knowledge Graph).

## Acknowledgments

The authors thank AstraZeneca Oncology Research and Development (ORD) and AstraZeneca Enterprise Artificial Intelligence (EAI) for their institutional support. The authors also thank the developers of the open-source systems used as baselines.

## Author Contributions

**N.N**. and **P.Ci**. conceived the project. **N.N**. and **P.Ci**. developed the system design and methodology. **N.N**., **P.Ca**., **B.G**., **I.J**., **G.Q**., and **P.Ci**. developed the software. **N.N**. designed and performed the analyses, and wrote the first draft of the manuscript. **A.H**. and **L.M**. provided project sponsorship. **N.N**., **A.H**., **L.M**., **R.A**., and **P.Ci**. provided strategic direction. All authors reviewed and revised the manuscript.

## Description of Additional Supplementary Files

**Supplementary Data 1**. Every answer to the constructed-record questions at each wave, for all systems, with the expected answer, the score, the judge’s ruling and the rubric (**Table 1**).

**Supplementary Data 2**. Every answer to the value questions on the first sample, for all systems, with the reference answer, the audited score on each behavior, the reasons and the rubric (**Table 2**).

**Supplementary Data 3**. Every answer to the timing pairs, for all systems, with the keyed dates and order, the audited scores, the reasons and the rubric (**Table 3**).

**Supplementary Data 4**. Every answer to the trial-census questions on the second sample, for all systems, with the audited scores on retrieval and evidence, the reasons and the rubric (**Table 4**).

